# Late germline Cas9 promoters enable efficient sex chromosome shredding in *Drosophila melanogaster*

**DOI:** 10.64898/2026.12.03.771003

**Authors:** Xihua Jia, Yingke Wu, Nan Liang, Xinrui Zhang, Yue Han, Jackson Champer

## Abstract

Genetic systems that bias the sex ratio of a population represent a promising strategy for wide-scale control of insect pests and disease vectors. One such approach, sex chromosome shredding, induces many DNA breaks on a sex chromosome during meiosis, thereby eliminating gametes carrying the targeted chromosome and skewing the offspring sex ratio. Recent advances have demonstrated the feasibility of engineering this trait using Cas9 and gRNAs that specifically recognize sex chromosome-specific repetitive sequences. However, though efficient in *Anopheles gambiae* and the medfly, effective shredding has been difficult to achieve in a model organism. In this study, we established sex chromosome shredders in *Drosophila melanogaster*. Using bioinformatic data, we identified repetitive sequence clusters that are both abundant and specific to sex chromosomes. When these repeats were targeted by Cas9, we observed significant sex-ratio distortion in progeny with some Cas9 expression systems. Among the 19 Cas9 promoters evaluated, the *Prosβ2R2* and *WDY* late germline promoters demonstrated particularly robust performance for shredding but not for homing drive. Operating either as an autosomal X-shredder construct or an X-linked Y-shredder gene drive, these systems achieved significant sex ratio distortions, skewing the offspring sex ratio to 64-75% female as Y-shredders and to 85-91% male as X-shredders. Notably, both *Prosβ2R2* and *WDY* are highly conserved across Dipterans, suggesting that this strategy may be broadly transferable to other species of interest.

## Introduction

Distorting the sex ratio of a population serves as a potent strategy for genetic pest control, as population suppression can be effectively achieved when either sex becomes critically scarce. Specifically, a female-biased sex ratio reduces the abundance of males available for reproduction, whereas a male-biased ratio directly diminishes the number of fertile females. Both trajectories can precipitate population collapse. Genetic sex-distorter systems offer promising and versatile genetic biocontrol strategies to suppress invasive species and disease vector populations, as they can be engineered in either self-limiting forms that disappear over time when releases cease or self-sustaining configurations that can propagate autonomously from a single release^1,2^.

Sex ratio distortion can arise from several mechanisms. For example, in *Drosophila simulans*, the Winters meiotic drive comprises the X-linked Distorter *Dox*, which targets Y-chromosomal repeats and eliminates Y-bearing sperm, thereby biasing progeny toward females^3^. In *Aedes aegypti*, a Y-linked distorter locus was proposed to disrupt X-bearing sperm formation by inducing X chromosome breakage during male meiosis I. Additionally, maternally transmitted endosymbionts can skew sex ratios through male killing or feminization^4,5^. Artificial manipulation of sexual differentiation pathways can also be employed to skew population sex ratios. Examples include modifying *doublesex* (*dsx*) alternative splicing in *Drosophila*^6^, though in this case the masculinized females are sterile. Ectopically expressing the male-determining factor (M factor) *Nix* is sufficient for full masculinization in *Ae. albopictus*^7^. Engineered systems in mice can produce male-only or female-only litters^8,9^.

Synthetic sex ratio distortion can also be achieved via direct nuclease approaches, exploiting the heterogametic nature of a species—whether male (XY) or female (ZW)—to “shred” and eliminate a specific sex chromosome. One strategy to engineer sex ratio distortion that has been proven in fruit flies is to target a haplolethal gene on the X chromosome in the male germline^10,11^. This will reduce the number of viable offspring and thus produce self-limiting population dynamics, even if the construct is located on the Y chromosome, allowing it to avoid construct-induced nonviability^12,13^. A version causing dominant female sterility rather than lethality with similar population dynamics has been engineered in *A. gambiae* on the Y chromosome^14^.

To retain high numbers of offspring and thus offer the possibility (depending on configuration) of a self-sustaining system, the sex chromosomes can be “shredded”^15–18^. During gametogenesis, multiple sites are targeted, to destroy the sex chromosome, rendering gametes nonviable. However, the number of offspring is not affected because there will still be sufficient sperm with intact chromosomes to fertilize eggs. This strategy is still self-limiting when the shredder is placed on an autosome, but it can become a self-sustaining gene drive if placed on the opposite sex chromosome, thus allowing spread throughout a population from a small release size. The suppressive power of such constructs is directly related to the rate at which they shred sex chromosomes. Early studies optimized I-PpoI on autosomes to degrade the X chromosome in *Anopheles gambiae*, producing mostly male progeny^16,18–20^. CRISPR-Cas9-mediated approaches, wherein the system is programmed with sex chromosome-targeting gRNAs for their selective elimination, have also been demonstrated. X-shredding successfully yielded biased male progeny in *A. gambiae*^21,22^ and could be transferred to *Anopheles arabiensis*^23^, but has less efficiency in *D. melanogaster*^24^. However, the latter study showed a significant reduction in the number of offspring due to possible cleavage-induced nonviability at the embryo level rather than the gamete level in addition to possible confounding effects of a target gene (albeit one that was not haplolethal in one portion of the study). Bunting *et al*. adopted the same design concept but found that their X-shredder mice lacked the expected male bias, with most transgenic males being subfertile, likely due to the unsuitability of the Cas9 promoters used^25^. Y chromosome shredding can also suppress populations by making one sex limiting, as demonstrated in cells^26^ and *A. gambiae*^27^.

This strategy demands meticulous regulation of nuclease activity. Otherwise, the cleavage efficiency may be compromised, or it could inadvertently disrupt gametogenesis, thereby impairing fertility and offspring fitness. Somatic activity could even make whole organisms nonviable. Thus, identifying an optimal promoter is a prerequisite to ensure precise spatiotemporal control, stringent tissue/cell-type specificity, and appropriate dosage of Cas9 expression. Current high-throughput omics technologies have revealed the complexity of spermatogenesis, which represents a developmental process with a significantly higher percentage of active transcribed genes in the male germline than in non-germline tissues^28–31^. In *A. gambiae*, the *β2-tubulin* promoter for Cas9 or I-PpoI produced progeny with high sex ratio bias while retaining high egg viability, either as an X-shredder^16,21^ or Y-shredder^11^. It was also successful, though only with moderate efficiency and loss of egg viability, in the medfly *Ceratitis capitata*^32^. The homologous *βtub85D* promoter, when used to drive Cas9 in *D. melanogaster*, yielded only low sex bias^10^. Thus, as for homing drives, efficiency in non-*Anopheles* organisms has considerable room for improvement. It is thought that late-germline promoters may offer the best performance for shredders, cleaving only after the chromosome may be required for germline cell viability. However, this has thus far not been explicitly tested, with multiple other promoters only tried in mouse experiments that did not produce sex-biased progeny^25^ and one test in *D. melanogaster* showing that the germline promoter *nanos* could not induce biased sex ratios^10^. Notably, the former study detected significant differences in the testes due to cleaved X chromosomes, suggesting the importance of Cas9 expression timing.

In this study, we employ single-cell transcriptomic data from *Drosophila melanogaster* to select and test 19 germline-specific promoters for shredder constructs. We identified several promoters that drive expression exclusively during or near male germline meiosis. Shredders constructed using these promoters cleave sex chromosomes with varying efficiency, with most yielding no sex bias or compromising fertility. However, shredders driven by the *WDY* (a Y-linked gene^33^) promoter yielded 91% sex distortion in favor of males for an X-shredder and 75% female progeny for the Y-shredder. Shredders driven by the *Prosβ2R2* promoter produced 85% male progeny for the X-shredder and 64% female progeny for the Y-shredder. Notably, the actual shredding efficiency is likely higher than these ratios indicate, as a considerable proportion of the minority-sex survivors exhibit sublethal abnormalities—including sterility and developmental delay. This mechanism has important implications for construct spread and suppressive power. Further, egg viability was also reduced in our tests, indicating that chromosomes were shredded both before and after fertilization. Our work expands the toolkit for engineering sex-distorter drive systems in insects and addresses a bottleneck caused by the shortage of elements with optimal germline expression patterns for chromosome shredding.

## Methods

### *In silico* selection of repetitive targets for sex chromosome shredding

To design multi-site sex chromosome targeting, CRISPR-Cas9 guide RNA (gRNA) candidate sequences were computationally screened using the *Drosophila melanogaster* reference genome (GCF_000001215.4, Release 6). Major chromosomes (X, 2L, 2R, 3L, 3R, 4, Y, and mitochondrial DNA) were extracted via the R package Biostrings, excluding unplaced scaffolds. Potential SpCas9 target sites containing a 20-nt protospacer and a canonical NGG PAM were mapped on both strands and subsequently deduplicated.

To evaluate target abundance, genome-wide patterns were queried across both strands of all chromosomes using the stringr package. Chromosome-specific and total genomic hit counts were computed simultaneously via parallel processing with pbmcapply. Candidate gRNAs were ultimately ranked by their target frequency within specific chromosomes to select optimal guides capable of inducing concurrent, multi-site double-strand breaks. Other criteria include overall GC content between 40-60%, avoiding poly-Ts, and avoiding gRNAs that potentially target protein-coding genes (Table S1).

### Choice of germline-specific genes for promoter candidates

Using single-cell transcriptomic data from the Fly Cell Atlas^34^, we focused on male germline-specific genes that were transcriptionally activated from early spermatogenesis through meiosis (Fig. 2A, Fig. S1). Two additional promoters were included, *nanos* and *βTub85D*, which have been previously reported for use in gene drive^24,35^ and shredder^10^ design in *Drosophila melanogaster*. *nanos* is transcriptionally expressed in the early germline and has been recognized as a favorable promoter for driving Cas9 protein expression in both sexes, though it does induce significant maternal deposition^36^. *βTub85D* is considered to be male-specific, with its transcription initiating during the meiotic stage^37^. Promoter regions were defined as the 5′ untranslated region (5′ UTR) plus approximately 1000 bp upstream or based on transcription factor binding densities from ReMap (2022). However, we attempted to avoid including coding sequences (CDS) or functional UTRs of adjacent genes in the selected promoter sequences, even if this meant somewhat reducing the total promoter length (Table S2).

**Fig. 1:**
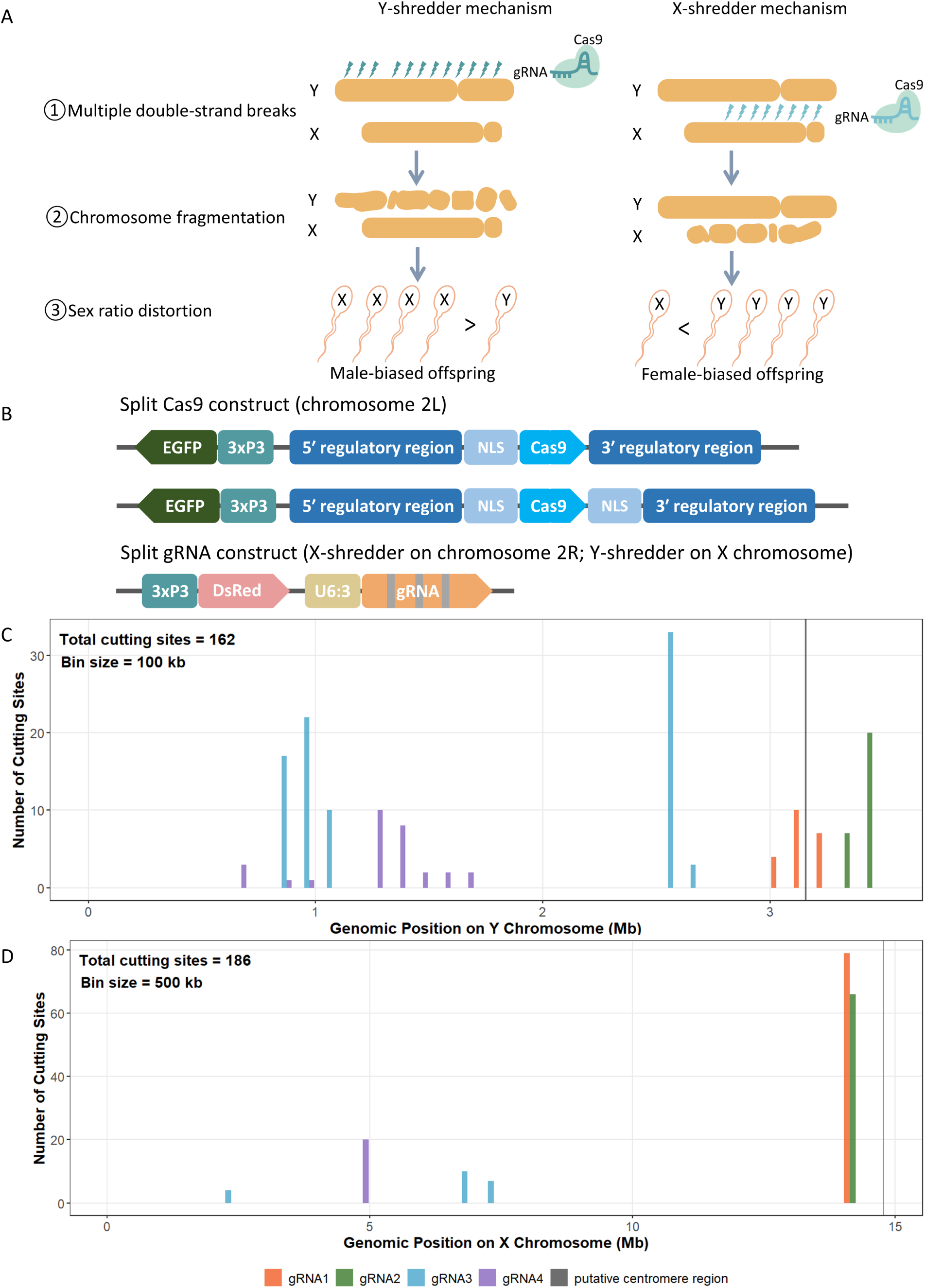
Mechanism and design of Y- and X-shredders in *Drosophila melanogaster*. **A.** Schematic illustration of the mechanism for Y- and X-shredders. Cas9 guided by chromosome-specific gRNAs generates multiple double-strand breaks in the targeted sex chromosome, resulting in chromosome fragmentation and reduced transmission of sperm carrying the damaged chromosome. This produces sex-biased offspring. **B.** The split shredder system includes two components: a Cas9 element and a gRNA element. The Cas9 element encodes either single-NLS Cas9 or dual-NLS Cas9 under the control of different promoters and the *nanos* 3′ UTR. It is located on chromosome 2L and contain an EGFP marker driven by the 3xP3 promoter. The gRNA element contains a DsRed marker driven by 3xP3 promoter and 4 gRNAs driven by the U6:3 promoter. The X-shredder gRNA construct is located on chromosome 2R, whereas the Y-shredder gRNA construct is located on the X chromosome. The DNA sequences of the specific gRNAs are listed in Table.S1. **C.** Distribution of target sites for four gRNAs along the sex chromosome sequence. Target sites were grouped into 100-kb bins for the Y-shredder (162 predicted cutting sites) and 500-kb bins for the X-shredder (186 predicted cutting sites). Only the assembled portion of the Y chromosome is shown, and unresolved highly repetitive heterochromatic regions are not included.

**Fig. 2:**
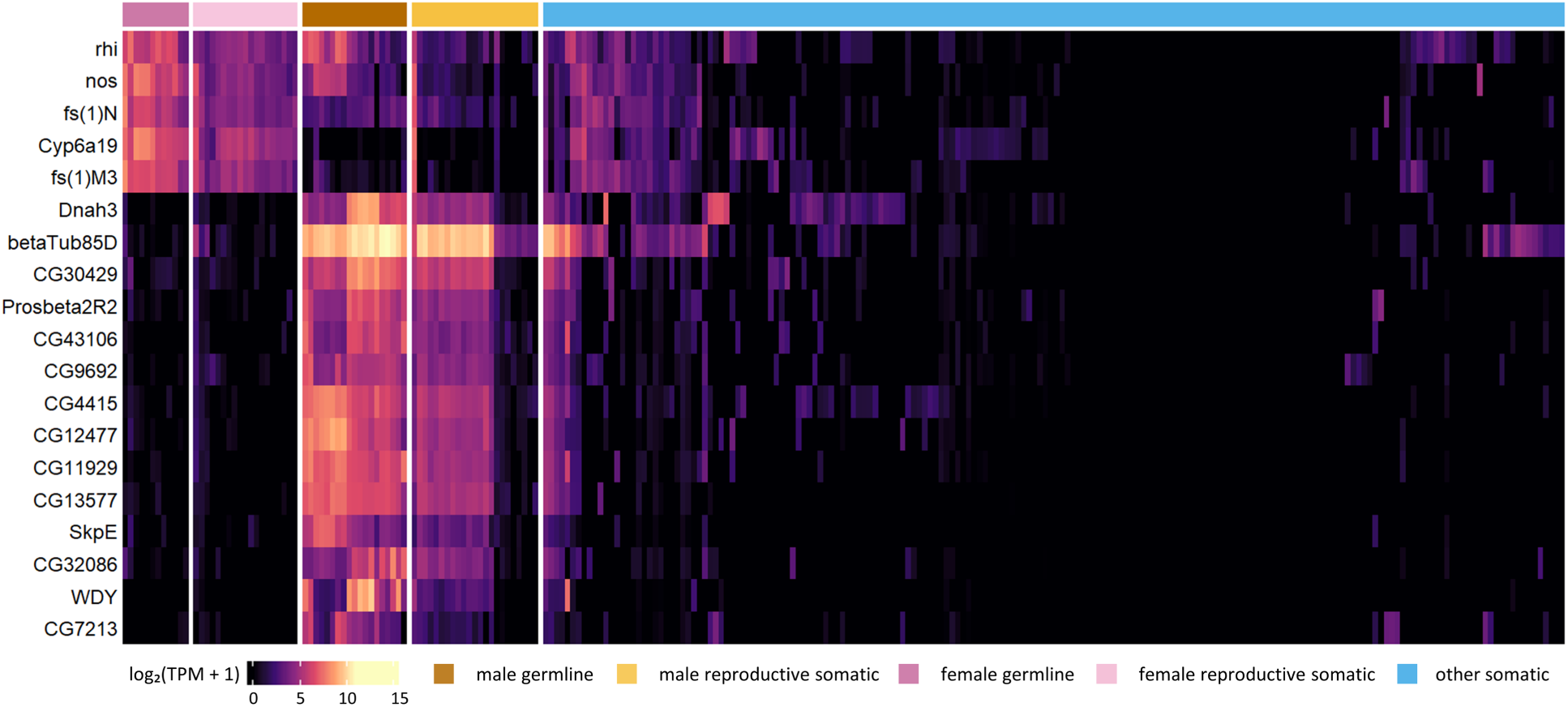
Single cell expression profiles of 19 promoter candidate genes. Raw Transcripts Per Million (TPM) were transformed to log_2_(TPM + 1) and color-mapped. Genes for 259 cell types were hierarchically clustered using Pearson correlation distance and average linkage, with cell types clustered independently within each predefined category. Data is from the Fly Cell Atlas^34^.

### Plasmid construction and development of transgenic lines

All plasmids were conducted using restriction enzyme (New England Biolabs) digests and PCR products. PCR employed Q5 Hot Start DNA Polymerase (New England Biolabs). Gibson assembly was performed using Assembly Master Mix (New England Biolabs), and products were transformed into DH5α competent cells (Vazyme). Plasmids for egg injection were purified with the ZymoPure Midiprep Kit (Zymo Research). Embryo microinjections were carried out by UniHuaii Company. The injection mixture was prepared as reported previously^35^. In brief, the injection mixture (10 mM Tris-HCl, 23 µM EDTA, pH 8.1) contained the donor, a Cas9 plasmid (TTChsp70c9), and a gRNA plasmid (BHDxyg1 or BHDacg1) at concentrations of 500, 500, and 100 ng/µL, respectively. All plasmid construction was confirmed by Sanger sequencing before injection. To obtain homozygous transgenic lines, the injected embryos were reared and crossed with wild-type *w^1118^* flies. The progeny with fluoresce in their eyes, which usually indicated successful insertion of the donor plasmid, were selected and crossed with each other for several generations (selecting the brightest individuals) until they were homozygous. Plasmid maps are available on GitHub (https://github.com/jchamper/Shredders).

### Fly rearing and phenotyping

*w^1118^* flies were reared at 25°C with a 14/10-hour day/night cycle. Modified Cornell standard cornmeal medium (10 g agar instead of 8 g per liter, supplemented with 5 g soy flour, and without the phosphoric acid) was provided as food every 2-3 weeks. Under these conditions, it usually takes ten days from mating setup for the progeny to begin eclosion. During phenotyping, flies were anesthetized with CO_2_ and examined with a stereo dissecting microscope. Fluorescent phenotype was observed using the NIGHTSEA system in the eyes. DsRed (red) served as a reporter for the gRNA element, and EGFP (green) served as the reporter for Cas9. Active “shredder” fruit flies exhibited both red and green fluorescence, while sibling fruit flies exhibiting only one of the two fluorescent signals served as non-shredder controls in fitness assays as described below.

To assess sterility and progeny sex ratio of male fruit flies, we set up crosses with one male plus 3-4 *w^1118^* virgin females in a vial (Fig. S2, Fig. S3). On day four if the male and at least one female were alive, it was counted as valid vial. The total number of male and female progeny were subsequently phenotyped through day sixteen. If no offspring were present, then the male was scored as sterile. *w^1118^* males were crossed to *w^1118^* virgin females as control. Experiments investigating the sterility and sex ratio in the progeny of female flies with active shredders were conducted by placing one virgin female and 1-2 *w^1118^* males in a vial and performing the same steps as described above. When the sex ratio was clearly skewed in the examined population, further checks were performed to assess the sterility of the minority progeny gender.

### Male mating competitiveness assay

Shredder males and non-shredder males were two to four days old and brothers from the same parents. Non-shredder males could be harboring either EGFP or DsRed, while active shredder males contained both EGFP and DsRed (a Cas9 line and a gRNA line). For mating competition assays, each vial contained one shredder male, one non-shredder male, and one *w^1118^* virgin female, which were allowed to remain together for twenty hours before transferring the pair of males to a new vial. A new *w^1118^* virgin female was added to the new vial for the next round of competition, and this process was repeated at least three times (Fig.S2, Fig.S3). If progeny in a vial had only one kind of fluorescence, then the non-shredder male was considered to have successfully mated. If progeny had both fluorescence colors, it indicated that the shredder male successfully mated.

### Egg viability assay

Shredder males and non-shredder males were two- to four-day-old brothers from the same parents. (Fig. S2, Fig. S3). They were crossed to *w^1118^* female virgins from the same batch with one male and one female per vial. Flies were transferred to a new vial within twenty hours, and eggs were then counted in each vial. This process was repeated at least three times. From the onset of eclosion onward, progeny were phenotyped.

To compare the eclosion timing between flies, two- to four-day-old female progeny of X-shredder males were compared to female *w^1118^* flies of similar age. Each female was crossed to one *w^1118^* male per vial. They were transferred to new food vials after approximately twenty hours, and this process was repeated at least three times. Eggs were counted daily. The eclosion rate by day eleven was calculated as the number of eclosed adults by this time divided by the total number of eggs.

### Genome sequencing

Genomic DNA was extracted from adult *Drosophila melanogaster* samples of the indicated genotypes, including controls and fertile or sterile progeny of X- and Y-shredder individuals using DNAzol Reagent (Thermo Fisher Scientific). Indexed whole-genome sequencing libraries were prepared from purified genomic DNA using the TruePrep DNA Library Prep Kit V2 from Illumina (Vazyme, TD503) and sequenced by GENEWIZ using the NovaSeq X Plus platform to generate paired-end 150-bp reads. Sequencing reads were processed against the *D. melanogaster* dm6 reference genome to generate genome-wide BigWig coverage tracks.

Genome-wide coverage was quantified in non-overlapping 10-kb windows using pyBigWig. To account for differences in sequencing depth, coverage values for each sample were normalized by the median coverage across autosomal chromosomes. Relative coverage was then calculated by dividing the normalized coverage of each sample by the median normalized coverage of the corresponding control group at each genomic window. Windows with non-finite or near-zero control coverage were excluded from ratio calculations. Relative coverage profiles were plotted along chromosome coordinates in R using ggplot2.

### Single fruit fly PCR

Flies were frozen, and DNA was extracted by grinding flies in DNAzol (Thermo Fisher). The DNA was used as a template for PCR using Q5 Hot Start DNA polymerase from New England Biolabs following the manufacturer’s protocol. The *Pp1Y2* gene of the Y chromosome was amplified using primers Pp1Y2-F (5′ TGAGTCGGCTGGAATTAACC 3′) and Pp1Y2-R1 (5′ TGTCAGGAACGTCACATGGT 3′). This allowed amplification of wild-type sequences, which are expected to be 218 bp in length. DNA amplicons were analyzed on 1.0% agarose gel.

### Statistical analysis of data

To control for potential batch effects from offspring reared in separate vials, we conducted batch analysis as reported in previous studies^38–40^. Proportion data were analyzed using binomial generalized linear mixed-effects models (GLMMs) implemented in the lme4 package in R, with vial included as a random effect. Estimated marginal proportions were calculated using the emmeans package and compared with the null expectation of 0.5 using two-sided Wald *z* tests. When a GLMM could not be fitted because all observations within a group belonged to a single outcome category, a two-sided exact binomial test was used instead.

Differences between experimental groups were assessed using binomial GLMMs with experimental group as a fixed effect and vial as a random effect, followed by pairwise comparisons using emmeans with Wald *z* tests.

For the mating competitiveness assay, the relative probability of RG versus G males winning was evaluated using a two-sided exact binomial test against a null probability of 0.5. Ties were excluded from the statistical analysis because they provided no directional information regarding the relative probability of winning. The analysis script is available on GitHub (https://github.com/jchamper/Shredders).

## Results

### Sex chromosome shredder design

This study aims to manipulate offspring sex ratios by designing constructs that completely shred the sex chromosomes. To this end, we developed an X-shredder and a Y-shredder. Each construct employs four guide RNAs (gRNAs) targeting multiple sites on the sex chromosome (Fig. 1A). This multiplexed, simultaneous cleavage of the target sex chromosome is expected to generate a large number of double-strand breaks (DSBs), exceeding the cell’s repair capacity and thereby resulting in a gamete sex bias. Accordingly, X-shredding is expected to bias offspring sex ratios toward males, whereas Y-shredding is expected to favor females. To facilitate independent evaluation of gRNA targeting strategy and Cas9 expression, both systems were split, meaning that the gRNA expression cassette and the Cas9 expression cassette were constructed separately and integrated at different genomic loci.

We evaluated a single gRNA strategy, but it only produced a modest bias in the sex ratio (Fig. S1). We therefore focused on a multiplex design containing four gRNAs. Each multiplex gRNA cassette contains four gRNAs expressed under the control of the U6:3 promoter and separated by transfer RNA (tRNA) sequences (Table S1). Sequence matching against the reference genome predicted 186 target sites for the X-shredder and 162 target sites for the Y-shredder on their target chromosomes (Fig. 1C). The gRNA cleavage sites are somewhat clustered, but still dispersed throughout the chromosome. Because sex chromosomes contain extensive repetitive sequences and some regions remain incompletely assembled or annotated, the actual number of target sites may exceed these estimates, particularly for the Y chromosome^27,41^. To identify individuals carrying the gRNA cassette, both constructs included a *Discosoma* red fluorescent protein (DsRed) marker driven by the 3×P3 promoter.

The Cas9 expression cassette is driven by different promoters, including previously reported constructs^42^ and constructs generated in this study (Table S2). All Cas9 constructs contained the *nanos* (*nos*) 3′ untranslated region (UTR), selected on the basis of its performance in our previous studies^35^, and an enhanced green fluorescent protein (EGFP) marker driven by the 3×P3 promoter.

All Cas9 expression cassettes were inserted into a neutral genomic site on *Drosophila melanogaster* chromosome 2L. Given the technical challenges associated with directly engineering and expressing genes on the Y chromosome, the X-shredder cassette, constructed using a design similar to the Y-shredder, was instead integrated into a neutral locus on chromosome 2R. For the Y-shredder, the multiplex gRNA expression cassette was inserted into a neutral site on the X chromosome (downstream of the *yellow* gene), making it a driving X (Fig. 1B) with similar super-mendelian inheritance as more thoroughly studied driving Y constructs. These neutral sites have been previously reported to have minimal fitness effects upon foreign gene insertion^24,40,42,43^.

### Selection of candidate Cas9 promoters

A successful shredder requires Cas9 expression to satisfy three key criteria: timing, abundance, and sex specificity. To address this, we examined 19 distinct transcriptional promoters derived from genes with detectable activity in the germline across various stages of gametogenesis (Fig. 2, Fig. S2). These genes may exhibit either sex-restricted or both-sex expression patterns. Among these, *nanos*, *CG4415*, *CG11929*, *CG13577*, *CG12477*, and *rhino* (*rhi*) are predominantly expressed in the early germline. Their regulatory elements have previously been used to drive Cas9 expression and achieve super-Mendelian transmission in homing gene-drive systems^24,42^. *Cyp6a19* and *fs(1)M3* are largely female-specific according to transcriptome data, but the homing gene drives developed from them proved functional in both or either male and female individuals^42^.

Given the importance of expression timing for sex chromosome shredding, we further examined candidates active at different stages of male gametogenesis. *Dnah3*, *CG30429*, *CG32086*, *Prosβ2R2*, and *WDY* have transcriptional activity that peaks just before meiosis. Their highest relative Transcripts Per Million (TPM) values vary, and the expression of these along the developmental timeline also differs somewhat. Candidates with premeiotic expression peaks generally exhibit relatively high transcript abundances, consistent with the restricted transcriptional activity during meiotic and postmeiotic stages of spermatogenesis. We also included *CG7213* and *CG9692*, whose expression peaks occur approximately midway through the premeiotic developmental stages (Fig. S2).

Among these candidates, *WDY* is a Y-linked gene expressed predominantly in the testes, with very low expression in somatic tissues^33^. It is required for sperm motility within the female reproductive tract and contributes to normal fertilization^44^. The Y-linkage of *WDY* ensures its male-specific expression pattern but does not necessarily guarantee that it will be male-specific when located on another chromosome. We also included the *βtub85D* promoter, which is active in the late male germline and has previously been tested in *Drosophila melanogaster* sex chromosome shredding systems, showing relatively low shredding efficiency^10^. Together, these regulatory elements allowed us to compare the effects of promoters associated with different temporal and sex-specific expression patterns on Cas9-mediated sex chromosome shredding.

### Late germline Cas9 promoters enable effective Y-shredding

To examine how Cas9 expression timing influences Y chromosome shredding, we compared promoters associated with different stages of spermatogenesis. Females carrying the multiple-gRNAs cassette were crossed to males carrying Cas9, and progeny carrying both elements were subsequently crossed to *w¹¹¹⁸* flies to assess fertility and offspring sex ratios (Fig. 3, Fig. S3). In males, Cas9 driven by promoters associated with early-to-mid germline development ( *CG13577*, *SkpE*, *CG4415*, *CG11929*, *CG12477*, *nanos*, *rhi*, *fs(1)N*, and *CG9692*) caused complete sterility. The same phenotype was observed with the *fs(1)M3* promoter, despite the relatively low transcript abundance of the corresponding gene in the early germline (Fig. 3A).

**Fig. 3:**
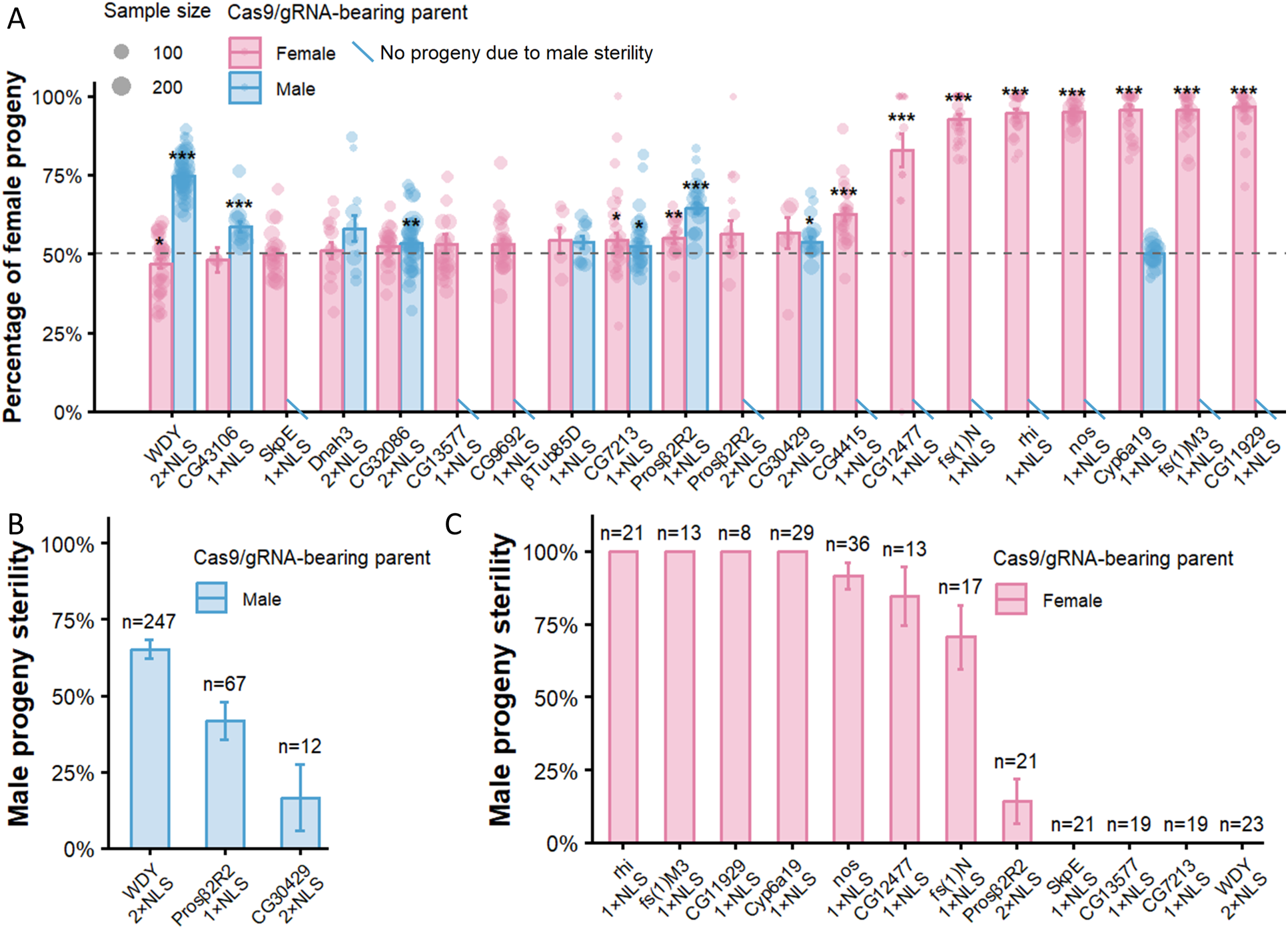
Screening of Cas9 promoters for Y-shredder performance. **A.** Percentage of female progeny from Y-shredder when paired with different Cas9 constructs. The Cas9 is driven by different candidate regulatory regions and containing either one or two NLSs. Pink and blue indicate crosses in which the Cas9/gRNA-bearing parent was female or male, respectively. Each dot represents an independent cross, with dot size representing the number of progeny. Error bars represent standard error of the mean. Asterisks indicate significant deviations from 50% (\**P* < 0.05; \*\**P* < 0.01; \*\*\**P* < 0.001). Source data are provided in Data Set S2. **B.** Percentage of sterile male progeny when the Cas9/gRNA-bearing parent was male. Only male progeny that were not positive for both DsRed and EGFP were tested. Error bars represent standard error of the mean. Source data are provided in Data Set S2. **C.** Percentage of sterile male progeny when the Cas9/gRNA-bearing parent was female. Plot structure and data source are as in part C.

In contrast, several promoters associated with later germline expression with peaks shortly before the onset of meiosis produced female-biased offspring while retaining male fertility. The strongest bias was observed with *WDY*, for which females accounted for 75% of the offspring. Approximately 67% of the male offspring were sterile (Fig. 3C), suggesting that some sperm carrying damaged or eliminated Y chromosomes remained capable of fertilization and that offspring sex ratios alone may underestimate the extent of Y chromosome damage. The proportions of female offspring were 65% for *Prosβ2R2*, 58% for *CG43106*, 57% for *Dnah3*, and 53% for *CG30429* (Fig. 3A). Males carrying the *Cyp6a19*-driven Cas9 construct produced no apparent sex-ratio bias, consistent with the predominantly female germline expression reported for this gene in previous transcriptomic analyses^42^.

To investigate the basis of sterility among male offspring, we performed sequencing analysis on two fertile and two sterile individuals. No obvious chromosomal abnormalities were detected in the two fertile males, whereas both sterile males showed evidence of Y chromosome damage. One sterile individual exhibited a pattern consistent with complete loss of the Y chromosome, while the other showed duplications in two locations on the Y chromosome, potentially accompanied by deletions in other regions (Fig. S4A, Fig. S5). These findings support an association between sterility in the examined male offspring and Y chromosome loss or structural abnormalities.

We also assessed the effects of the Y-shredder system when inherited from female parents. Although females lack Y chromosome targets, females carrying certain Cas9 constructs together with the Y-shredder cassette produced offspring that were up to 96% female (Fig. 3A), and all surviving male offspring were sterile (Fig. 3B). These observations are consistent with post-fertilization cleavage of the paternal Y chromosome by maternally deposited Cas9 and gRNAs. Extensive Y chromosome damage could compromise male embryo viability, whereas loss of the Y chromosome in some surviving embryos could permit development into sterile XO males.

### Effective X-shredding with late germline promoters

Given the performance of *WDY* and *Prosβ2R2* in the Y-shredder assays, we next evaluated these promoters, together with several other candidates, in the X-shredder system using a similar crossing scheme (Fig. S6). Our results demonstrate that *WDY* and *Prosβ2R2* did indeed allow for X-shredding with higher inheritance bias than for Y-shredding in our constructs (Fig. 4A). In a trans-heterozygous male, *WDY* showed a male progeny bias of 91%, while *Prosβ2R2* biased inheritance to 83% when Cas9 had a single NLS, and perhaps 99% with two NLSs. However, few offspring were recovered from the latter, suggesting high rates of male sterility.

**Fig. 4:**
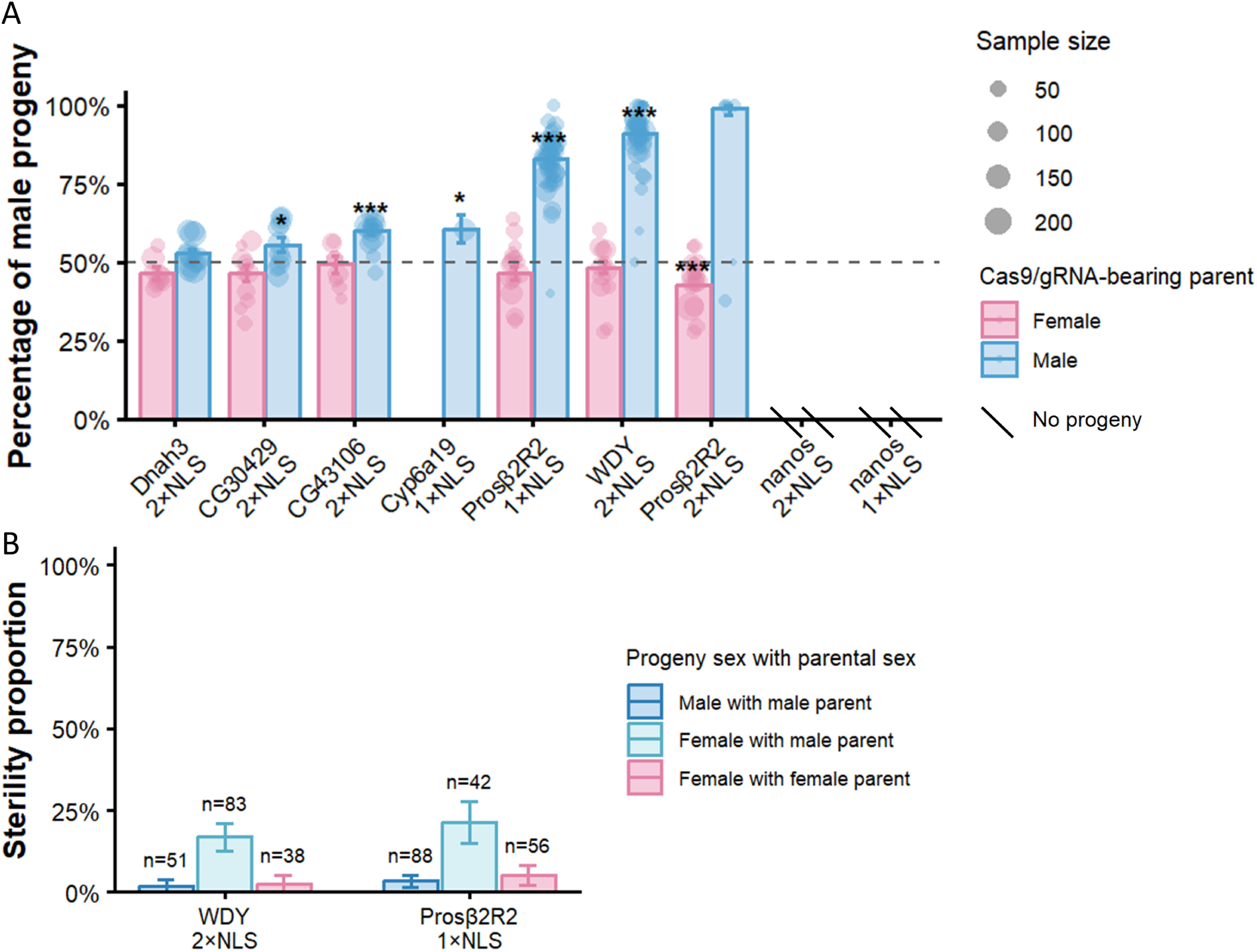
Screening of Cas9 promoters for X-shredder performance. **A.** Percentage of female progeny X-shredder when paired with different Cas9 constructs. The Cas9 is driven by different candidate regulatory regions and containing either one or two NLS. Pink and blue indicate crosses in which the Cas9/gRNA-bearing parent was female or male, respectively. Each dot represents an independent cross, with dot size representing the number of progeny. Error bars represent standard error of the mean. Asterisks indicate significant deviations from 50% (\**P* < 0.05; \*\**P* < 0.01; \*\*\**P* < 0.001). Source data are provided in Data Set S3. **B.** Sterility in progeny of Cas9/gRNA-bearing parents. Sterility proportions were assessed in male or female progeny derived from male or female parents carrying the Cas9/gRNA constructs. Error bars represent standard error of the mean. Source data are provided in Data Set S3.

Analogous to the Y-shredder, female progeny of males with these promoters had moderate sterility rates (Fig. 4B, Fig. S6), suggesting that some sperm with shredded or partially shredded chromosomes still fertilize eggs and produce viable offspring. In contrast to *WDY* and *Prosβ2R2*, the *nanos* promoter induced complete male sterility, as previously reported. Other promoters for Cas9 produced little to no sex ratio bias.

To investigate the basis of sterility in female offspring, we examined sequencing data from fertile and sterile females produced by the X-shredder system. Fertile females showed largely normal X chromosome coverage profiles, though possible small duplications or deletions suggested that the X-shredder did have some effect, but not sufficient to induce a major phenotype. In contrast, sterile females showed evidence of more extensive chromosomal duplications (Fig. S4B). These results suggest that structural abnormalities arising after X chromosome shredding may contribute to sterility in surviving female offspring.

We also examined the effects of the X-shredder system in females. For most promoter constructs, females carrying both Cas9 and the X-shredder cassette showed no apparent fertility defects and produced offspring without a pronounced sex ratio bias (Fig. 4A). However, Cas9 driven by the early germline promoters *nanos* and *Cyp6a19* caused complete female sterility. In the *WDY* and *Prosβ2R2* configurations, which produced strong sex-ratio distortion through male parents, offspring produced by female carriers retained fertility (Fig. 4B).

### Sex ratio distortion is associated with both gamete loss and embryonic lethality

To assess possible fitness effects associated with sex chromosome shredding, we first measured male mating competitiveness. Shredder males and control brothers were placed in the same vial with a single *w¹¹¹⁸* virgin female, and paternity was determined from the fluorescent eye markers of their offspring. We assessed both the *WDY* and *Prosβ2R2* promoters. Neither the Y-shredder nor the X-shredder males showed statistically significant differences in mating competitiveness relative to their respective controls (Fig. 5A,B).

**Fig. 5:**
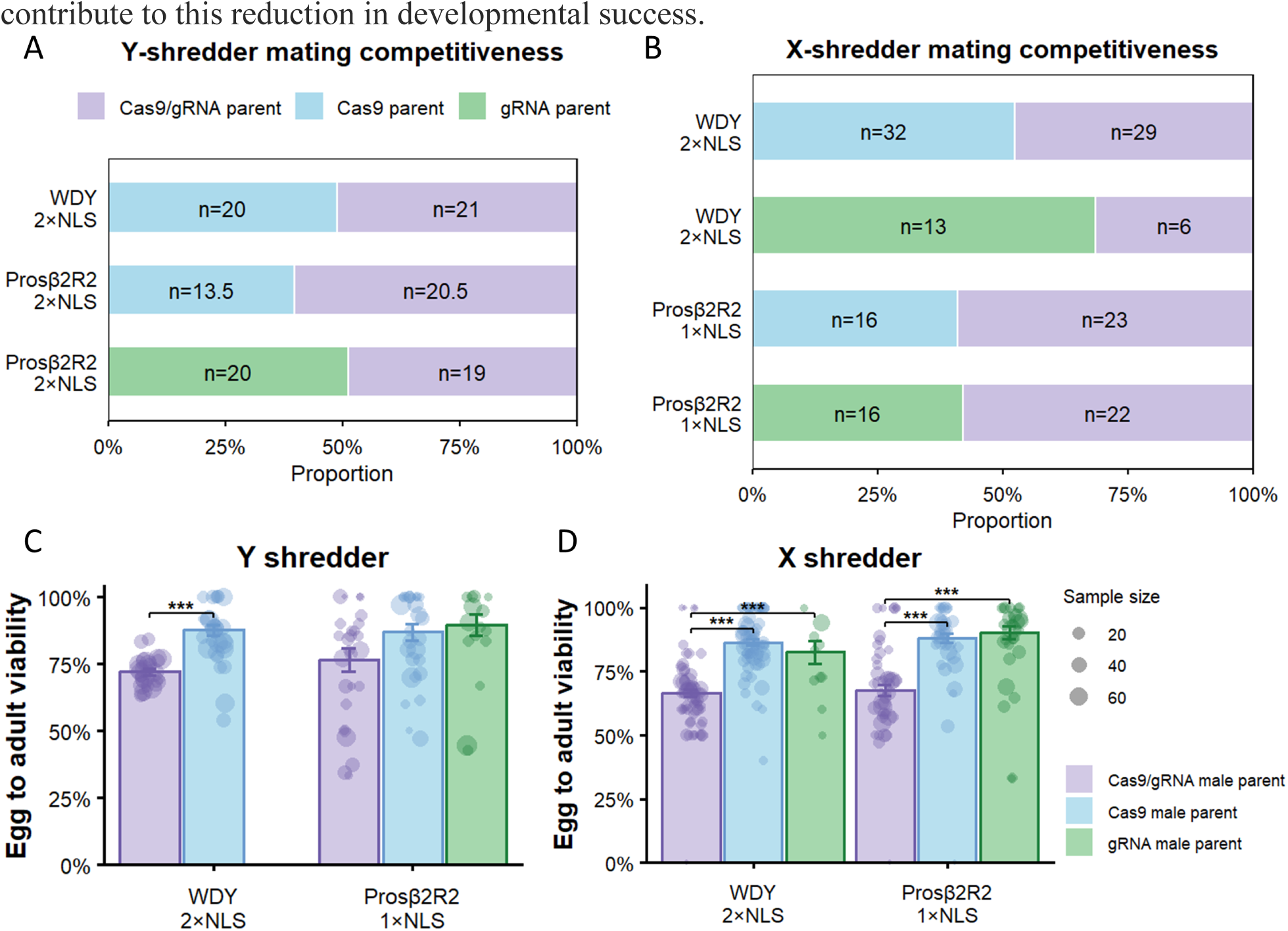
Mating competitiveness and egg viability effects of the X- and Y-shredder systems. **A.** Relative mating success of Y-shredder males carrying both Cas9 and gRNA when competing with control males carrying Cas9 alone or gRNA alone. Source data are provided in Data Set S4. Bars show the proportion of mating success attributed to each competing genotype. Values within the bars indicate the corresponding mating success counts, with tied outcomes contributing 0.5 to each genotype. **B.** As above, but showing relative mating success of X-shredder males carrying both Cas9 and gRNA when competing with control males carrying Cas9 alone or gRNA alone. Source data are provided in Data Set S5. **C.** Egg to adult viability associated with Y-shredder constructs. Each dot represents an independent replicate, and dot size represents the number of eggs scored. Error bars represent standard error of the mean. Asterisks indicate significant differences relative to the Cas9/gRNA-bearing group (\**P* < 0.05; \*\**P* < 0.01; \*\*\**P* < 0.001). Source data are provided in Data Set S6. **D.** As above, but egg to adult viability associated with X-shredder constructs. Source data are provided in Data Set S7.

We also examined offspring developmental progression in the X-shredder system. A smaller proportion of eggs from crosses involving *WDY*-driven X-shredder males developed into adults within 11 days compared to the *w¹¹¹⁸* control crosses (Fig. S7). Chromosomal damage may contribute to this reduction in developmental success.

We next assessed overall egg-to-adult viability. Results show that the Y-shredder had a reduced egg viability of 72% for *WDY*, or approximately 82% viability relative to the control (Fig. 5C). If the observed sex ratio distortion resulted exclusively from the embryonic lethality of male offspring, the expected relative egg viability would be approximately 67%, substantially lower than the observed 82%. This difference suggests that, in addition to embryonic lethality, some Y-bearing sperm may lose their ability to fertilize eggs following chromosome shredding. The reduction in egg viability is also consistent with the possibility that some sperm carrying damaged Y chromosomes retain fertilization capacity but produce embryos that fail to develop. Similarly, the *Prosβ2R2*-driven Y-shredder exhibited an egg viability of 77%, equivalent to approximately 87% of the control, compared with an expected relative viability of 78% under a model in which sex ratio distortion arises entirely from embryonic lethality. Together, these results suggest that both pre-fertilization impairment of Y-bearing sperm and post-fertilization embryonic lethality contribute to the observed sex ratio distortion. To further estimate the relative contributions of these processes, we combined progeny sex ratios, egg viability, and the fertility of surviving male offspring under a simplified model that attributes the measured reduction in egg viability primarily to embryonic developmental failure. For the *WDY*-driven Y-shredder, we estimated that approximately 31% of Y-bearing sperm failed to contribute to successful fertilization, 36% fertilized eggs but resulted in nonviable embryos, 22% produced viable but sterile male offspring, and the remaining 12% produced fertile male offspring. The corresponding estimated proportions for the *Prosβ2R2*-driven Y-shredder using single-NLS Cas9 were 19%, 26%, 23%, and 32%, respectively.

The X-shredder showed larger reductions in egg viability relative to the corresponding control (Fig. 5D). Egg viability was close to 67% for both promoters, corresponding to 77% egg viability relative to the controls. If offspring sex bias was caused entirely from embryo nonviability, then the egg viability would be only 55% for WDY and 60% for *Prosβ2R2*, both lower than the observed values. As with the Y-shredder, these differences suggest that both the loss of functional X-bearing sperm before fertilization and embryonic lethality contribute to sex ratio distortion. Assuming, as above, that all effects were directly from chromosome shredding, we estimated the performance of each system. For the *WDY*-Cas9 X-shredder, 46% of X chromosomes were shredded with gamete nonviability, 44% of X chromosomes were shredded with egg nonviability, 2% of X chromosomes were affected sufficiently to sterilize female offspring, and 8% of X chromosomes were sufficiently unaffected to support fertile offspring. When supported by *Prosβ2R2* with one NLS, these figures become 31%, 48%, 4%, and 16%, respectively.

### Late germline promoters are not efficient for homing gene drive

We note that several Cas9 promoters that were efficient in homing gene drives had poor performance when supporting shredders. We were thus interested in testing whether an efficient shredder promoter could be effective for homing drive and whether *βTub85D*, successful in *Anopheles* shredders, would be better for homing drives in *D. melanogaster*.

In homing drives, HDR-dependent drive conversion is detected by the frequency of progeny with the drive compared to Mendelian expectation. We found that *βTub85D* was unable to bias inheritance in a split suppression drive^38^, indicating potentially overall low activity (Fig. S8). We tested the best-performing Cas9 construct, *WDY*, using our established and validated single-gRNA homing gene drive systems targeting *yellow* and *cinnabar*^42^. No significant transmission bias was observed in any test (Fig. S8). Given that the endogenous *WDY* gene is predominantly expressed in the male germline, we further investigated Cas9 cleavage activity and DNA repair outcomes in the male germline when Cas9 expression was driven by the *WDY* promoter.

To investigate why the *WDY* promoter failed to support efficient homing drive conversion, we crossed males carrying the *cinnabar* drive element with *w^1118^* females and sequenced the target locus in progeny that did not inherit the drive allele. This revealed Cas9-induced mutations at the target site in eight of ten examined progeny, indicating that Cas9 driven by the *WDY* promoter retained substantial cleavage activity in the male germline (Fig. S9). These findings suggest that the lack of drive conversion was not the result of insufficient Cas9 cleavage activity, but may instead be associated with the choice of DNA repair pathway following double-strand break formation, with cleavage events preferentially repaired through end joining rather than homology-directed repair.

## Discussion

In this study, sex chromosome shredders were designed and constructed to achieve artificial manipulation of offspring sex ratios. We developed both an X-shredder and a Y-shredder, each carrying multiplexed four gRNAs. Among 19 tested promoters, *WDY* and *Prosβ2R2* produced potent sex chromosome shredders. The *WDY* promoter-driven X-shredder achieved a biased sex ratio in progeny of 91%, with at least some additional progeny sterile, albeit with some fitness costs to the parent. The Y-shredder was nearly as effective, but with a somewhat higher proportion of sterile progeny rather than gamete-level shredding. Our results also revealed that both males and females with shredders were sterile or subfertile when using early germline promoters (*nanos* and *CG11929* for example). These same promoters, when driving Y-shredder expression in females, induced strong maternal Cas9 deposition that biased offspring sex ratios to up to 96% female, while all male offspring were completely sterile. Overall, this study demonstrates the highest efficiency shredders in *Drosophila melanogaster* reported to date, suggests that both gamete- and embryo-effect shredding took place at appreciable rates, and provides a possible reference for future genetic control strategies targeting other pests with heteromorphic sex chromosomes.

In such species, spermatogenesis offers a unique entry point for engineering synthetic meiotic drive systems to selectively bias offspring genotypes. A critical prerequisite for these strategies is a male germline-specific promoter that drives expression within a narrow developmental window, thereby restricting Cas9 activity to safeguard male fertility and gametic fitness. For instance, the *β2-tubulin* (AGAP008622) promoter has been successfully utilized to efficiently drive Cas9 expression in *Anopheles gambiae*, with an X-shredder achieving nearly 95% male progeny bias^21^. However, our system failed to replicate this efficiency in *D. melanogaster* using the ortholog *βTub85D* promoter, which has long been recognized as testis-specific^37,45^. Furthermore, single-cell RNA-sequencing data reveals that *βTub85D* transcription spans the entire male germline with peak activity around and after meiosis^34^. This broad expression profile suggests that its promoter may be unsuitable for driving a sex chromosome shredder, damaging some chromosomes too early. Although *βTub85D* exhibits considerably higher transcriptional activity in the male gonads (Fig. 2, Fig. S2), shredders based on it did not alter the progeny sex ratio. Single-cell transcriptomic data from *Anopheles gambiae* spermatogenesis may provide a potential clue: the *β-tubulin* gene (AGAP008622) is activated from meiosis onward in *A. gambiae*^46^, a narrower window than *βTub85D* in *D. melanogaster*. However, the exact molecular underpinnings driving this stark contrast in promoter performance between mosquitoes and fruit flies remain unclear. Noting that our *βTub85D* Cas9 cassette includes only a single nuclear localization signal, potentially limiting efficiency.

Promoters ideal for sex chromosome shredders typically drive Cas9 expression during or around meiosis, consistent with published reports^17,31,47,48^. While results of this study also conform to this trend (Fig. S2), selecting suitable promoters for shredder construction remains inherently challenging owing to several distinctive features of spermatogenesis. These include the uncoupling of transcription and translation, the repression of transcripts destined for late developmental stages, and the occurrence of transcriptional bursts in primary spermatocytes prior to meiotic entry. Moreover, widespread transcription does not always result in protein production ^49^. In our study, five candidate genes, *Dnah3*, *CG30429*, *CG32086*, *Prosβ2R2*, and *WDY*, exhibit similar peak activity windows and transcriptional intensities (Fig. 2). However, their shredder efficiency differs markedly, perhaps because their transcriptional patterns diverge during spermatogenesis. *Prosβ2R2* and *WDY* show relatively higher cytoplasmic transcript levels than the others^28^, which may partially account for their improved shredder performance (Fig. S10). Nevertheless, the transcriptional dynamics of these two genes have some differences. *Prosβ2R2* transcription peaks around meiosis but maintains some expression during early spermatogenesis. This might explain why the *Prosβ2R2* Y-shredder males with 2NLS-Cas9 were sterile. It should also be noted that our promoter-Cas9 constructs, integrated at a non-native site with the *nanos* 3’ UTR, may have altered expressed compared to their native genes, accounting for some of these differences. Given that several studies have demonstrated post-meiotic transcriptional activation for a subset of germline genes^28,50,51^, restricting Cas9 activity strictly to this haploid stage represents a promising potential future approach to further offset any marginal fitness penalties, though it remains unclear exactly how this could be achieved in practice.

The transcriptional activity of *WDY* peaks near meiosis during spermatogenesis. Because the *Prosβ2R2* promoter (which also exhibits basal expression prior to meiosis) showed statistically significant drive conversion efficacy in our standard *yellow* gene homing system^42^, we assessed whether *WDY*-Cas9 could trigger homing as well. However, *WDY*-Cas9 induced no detectable bias in drive inheritance, despite evidence of substantial cleavage activity in males (Fig. S9). This discrepancy suggests that expression during late germline development appears sufficient and perhaps necessary to support efficient sex chromosome shredding but does not effectively promote the HDR-mediated drive conversion required for homing gene drives. These findings further highlight the importance of Cas9 expression timing and the associated DNA repair environment in determining the performance of different genetic control systems.

The addition of a second NLS enhances Cas9 nuclear transport and gene-editing efficiency^24,52^. However, its impact on chromosome shredding depends on the specific scenario. In our study, the 2NLS *Prosβ2R2*-Cas9 Y-shredders were male-sterile, and X-shredders had 74% sterility, whereas their single-NLS counterparts were fertile and could significantly bias sex ratios (Fig. 3A, Fig. 4A). Our top-performing shredder, *WDY*-Cas9, utilizes 2NLS due to its lower baseline activity. These findings underscore that maintaining an optimal threshold of active Cas9 is critical. Because both sex chromosomes are required for many normal cellular operations, premature or accelerated chromosome degradation can disrupt male gametogenesis. Our results demonstrate this biological constraint, showing that strong early promoters with even a single NLS induce sterility (Fig. 3). Overall, the optimal number of NLSs likely requires adjustment based on the specific promoter.

The presence of multiple Cas9-targetable repetitive sequences on the sex chromosome is a prerequisite for designing and generating a sex chromosome shredder. Most eukaryotic genomes have many such elements, and sex chromosomes are no exception, even for ZW chromosomes in Lepidoptera^53,54^. Sex chromosome shredders exploit this feature of the genome. Notably, the genomes of dipteran pests *Drosophila suzukii, Ceratitis capitata*, and *Bactrocera dorsalis* resemble those of *D. melanogaster* in being repeat-rich^55^. Furthermore, X chromosomes of *D. suzukii* and *D. melanogaster* share deep evolutionary identity and high sequence synteny^56^. Meccariello *et al*. developed an X-shredder in *C. capitata* that yielded up to ∼80% male offspring^32^. Thus, identifying gRNAs that target multiple sites on the sex chromosomes is theoretically achievable and practically attainable in at least a wide range of species. At the protein level, *WDY* and *Prosβ2R2* exhibit high evolutionary conservation. *WDY* shares an overall protein sequence identity of 86.7% and 59.9% with the orthologous protein in *C. capitata* and *D. suzukii*, respectively, including near-complete identity within their core catalytic domains. These strong genomic parallels indicate that the functional units in our fruit fly model are potentially transferable to non-model species, at least as starting points for further optimization.

While the Y-shredder we constructed was already a gene drive on its own, the X-shredder would only be a gene drive if placed in the Y chromosome or linked to another mechanism that could ensure biased inheritance. When placed on the opposite sex chromosome, both shredders rely on gamete-level efficiency to spread through populations. This is necessary to overcome direct fitness costs that would apply to shredder individuals and their shredder offspring (note that such direct fitness costs do not include non-shredder offspring rendered nonviable at the egg level) and will determine how quickly the system spreads through the population. While our systems achieved high sex bias, their gamete shredding efficiency was more moderate, but likely still sufficient to support spread through populations. This is distinct from the potential suppressive power of such systems when they fixate. Such suppressive power is a function of how many fertile wild-type individuals of the minority sex remain. Thus, gamete shredding, embryo nonviability, and offspring sterility all contribute to suppressive power, which was thus fairly high for our constructs, perhaps sufficient to induce population collapse depending on the specific target’s ecology.

The results reported here show that by utilizing sex chromosome repetitive sequence targets combined with the appropriate expression regulatory elements of Cas9, it is possible to efficiently eliminate X-bearing or Y-bearing sperm during spermatogenesis in fruit flies, thereby achieving highly biased sex ratios. This will allow future investigation of high-performance shredders using the *D. melanogaster* model, which has been useful for other transgenic insect approaches. Our specific Cas9 promoters that showed high efficiency may also aid future investigations in pest species of interest.

## Supporting information

Supplemental Data Sets

## Acknowledgements

This study was supported by the Center for Life Sciences and the National Natural Science Foundation of China (32270672, W2432018).

## Supplemental Information

**Supplementary Figure 1.**
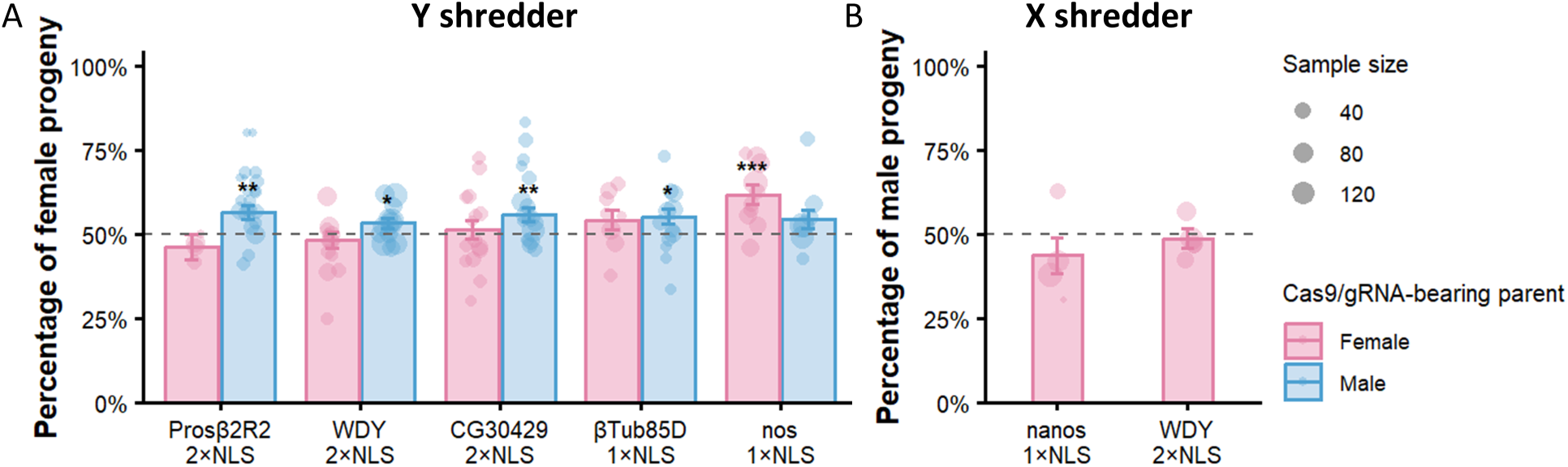
Sex ratio distortion induced by shredder systems with single gRNA. **A.** Percentage of female progeny produced by the single gRNA Y-shredder system supported by different Cas9 constructs. This Y-shredder construct was predicted to target 29 sites along the Y chromosome but produced only a modest female bias. Source data are provided in Data Set S2. Error bars represent standard error of the mean. Each dot represents an independent cross, with dot size representing the number of progeny. Asterisks indicate significant deviations from 50% (\**P* < 0.05; \*\**P* < 0.01; \*\*\**P* < 0.001). **B.** As above, but percentage of male progeny produced by the single gRNA X-shredder system supported by different Cas9 constructs. This construct targets the X-linked gene *Mud* (FBgn0002873) and has 8 predicted cleavage sites, but did not produce a detectable sex-ratio bias. Source data are provided in Data Set S8.

**Supplementary Figure 2.**
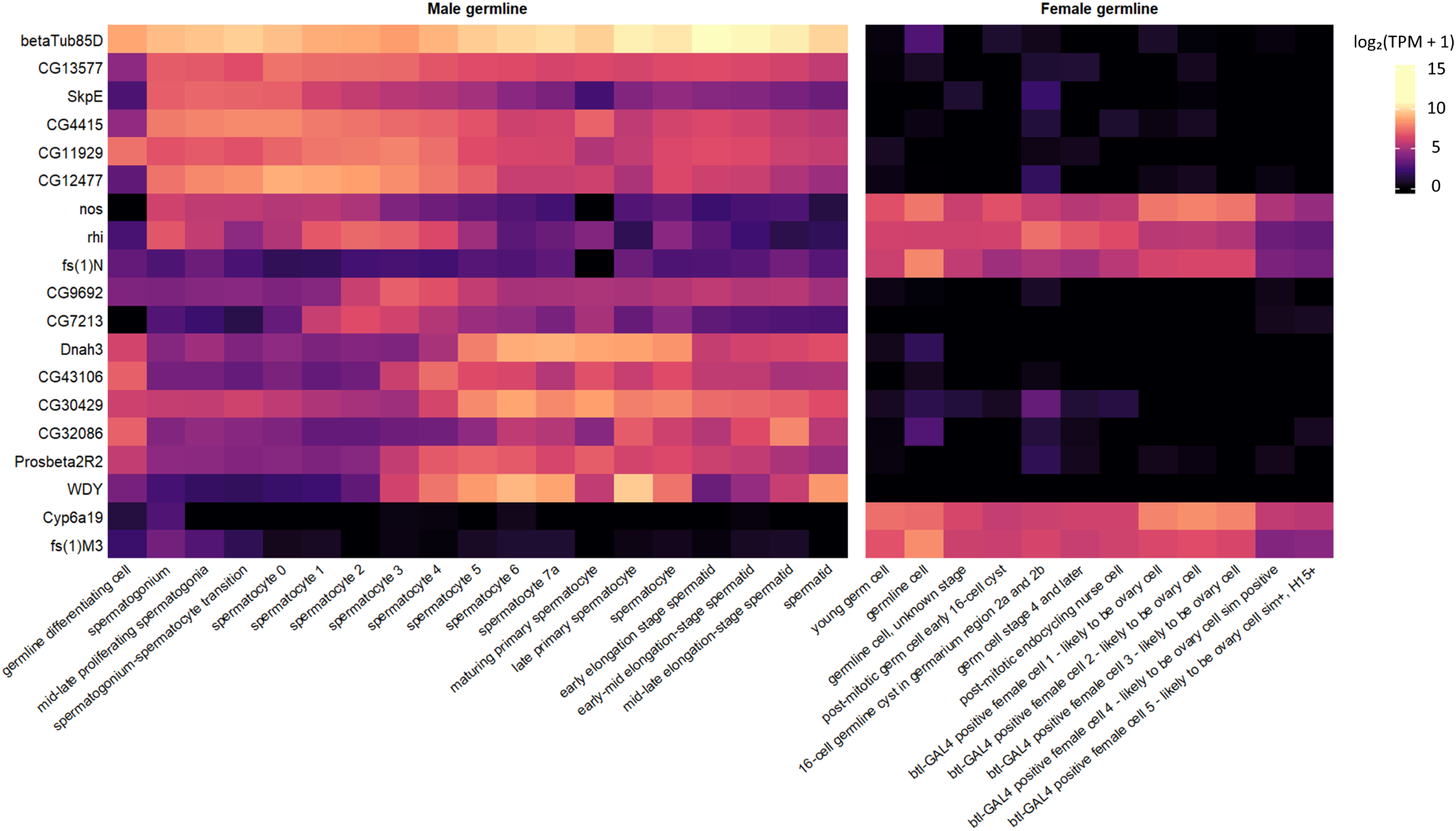
Germline cell expression profiles of promoter-candidate genes in *Drosophila melanogaster*. The heatmap displays the expression profiles of 19 gene candidates across 259 single cell subtypes from the Fly Cell Atlas. Raw Transcripts Per Million (TPM) were transformed to log_2_(TPM + 1) and color-mapped. Cell types were reordered to best approximate temporal position in gamete development (earlier cells are to the left).

**Supplementary Figure 3.**
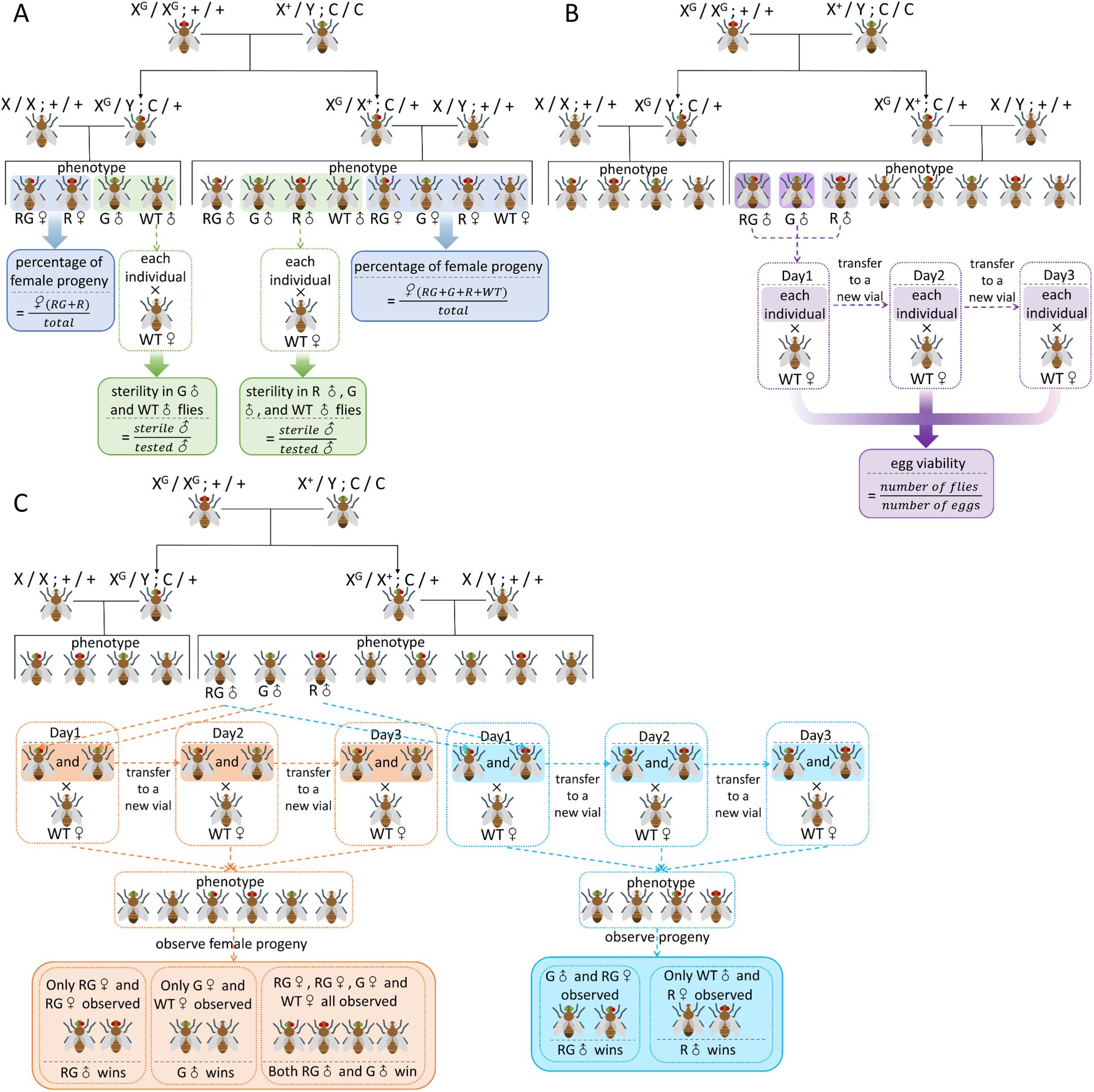
Crossing schemes and calculation of Y-shredder performance parameters. **A.** Cross scheme used to assess sex-ratio distortion and male sterility. Flies homozygous for the gRNA construct were crossed with flies homozygous for the Cas9 construct to generate Cas9/gRNA-bearing males and females, which were subsequently crossed with wild-type flies. Progeny were classified by sex and fluorescent phenotype. Male progeny that were not simultaneously positive for DsRed and EGFP were individually crossed with wild-type (WT) females to assess fertility. **B.** Cross scheme used to assess egg to adult viability. Cas9/gRNA-bearing males and Cas9-only males were assessed in separate crosses. Each individual male was paired with a wild-type female for three consecutive days and transferred to a fresh vial each day. Egg to adult viability was calculated as the number of adult flies divided by the number of eggs. **C.** Cross scheme used to assess male mating competitiveness. One Cas9/gRNA-bearing male and one Cas9-only male were placed together with a wild-type female. For three consecutive days, both males were transferred together to a fresh vial containing a new wild-type female. Paternity was inferred from the fluorescent and sex phenotypes of the progeny.

**Supplementary Figure 4.**
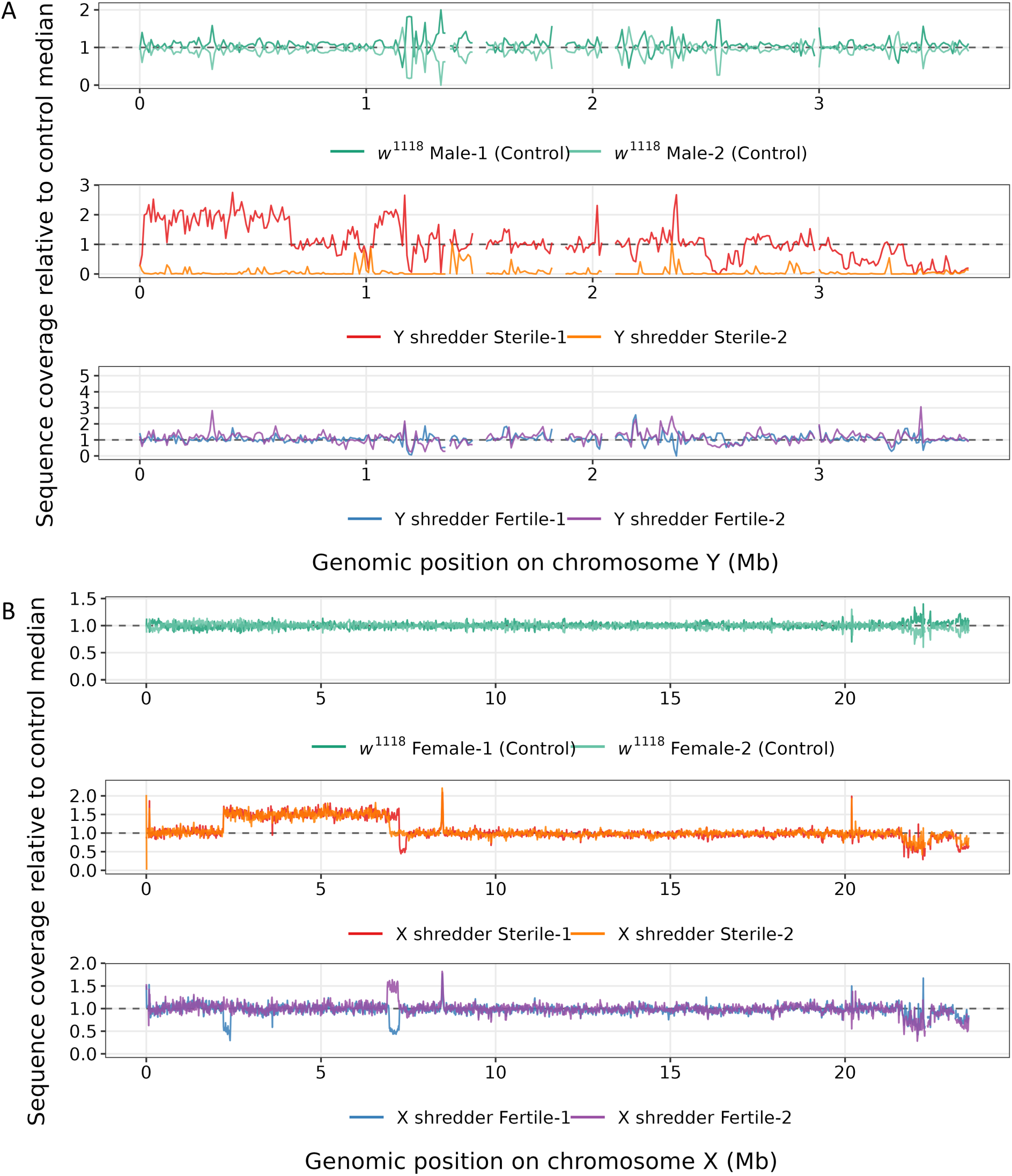
Relative sequencing coverage across the target sex chromosomes in fertile and sterile shredder flies. **A.** Relative sequencing coverage across the assembled Y chromosome sequence in wild-type male controls (top), sterile Y-shredder males (middle), and fertile Y-shredder males (bottom). Only the assembled Y chromosome sequence represented in the reference genome is shown, so the genomic coordinates displayed do not represent the full physical length of the Y chromosome. **B.** Relative sequencing coverage across the X chromosome in wild-type female controls (top), sterile X-shredder females (middle), and fertile X-shredder females (bottom). For all panels, sequencing coverage was calculated in 10-kb genomic bins and normalized to the median coverage of the corresponding control samples. The dashed horizontal line indicates a relative coverage of 1, and each colored line represents an independent biological replicate.

**Supplementary Figure 5.**
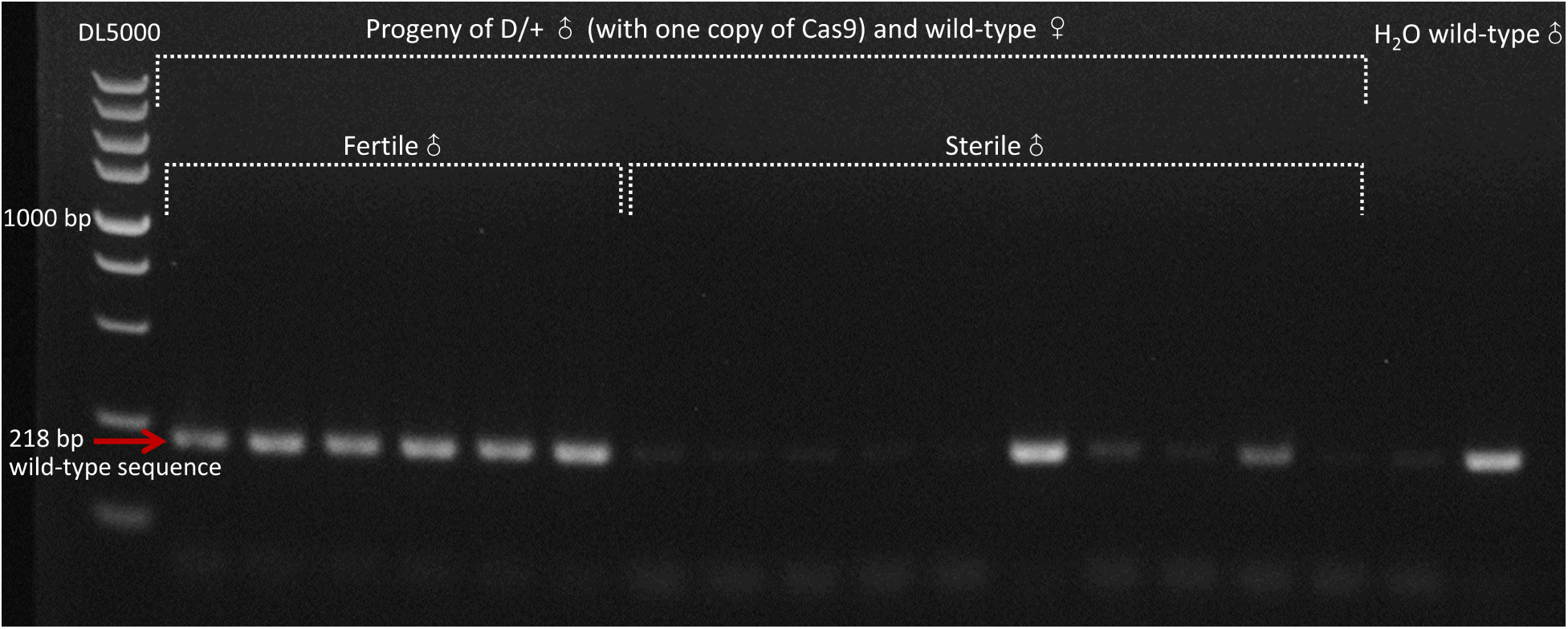
PCR validation of target sequence amplification in fertile and sterile male progeny from Y-shredder males. PCR amplification was performed using genomic DNA from progeny of Cas9/gRNA-bearing males crossed with wild-type females. The expected size of the wild-type amplicon is 218 bp. Fertile and sterile male progeny were analyzed to assess the presence of the target sequence. H_2_O and wild-type male genomic DNA were included as negative and positive controls, respectively.

**Supplementary Figure 6.**
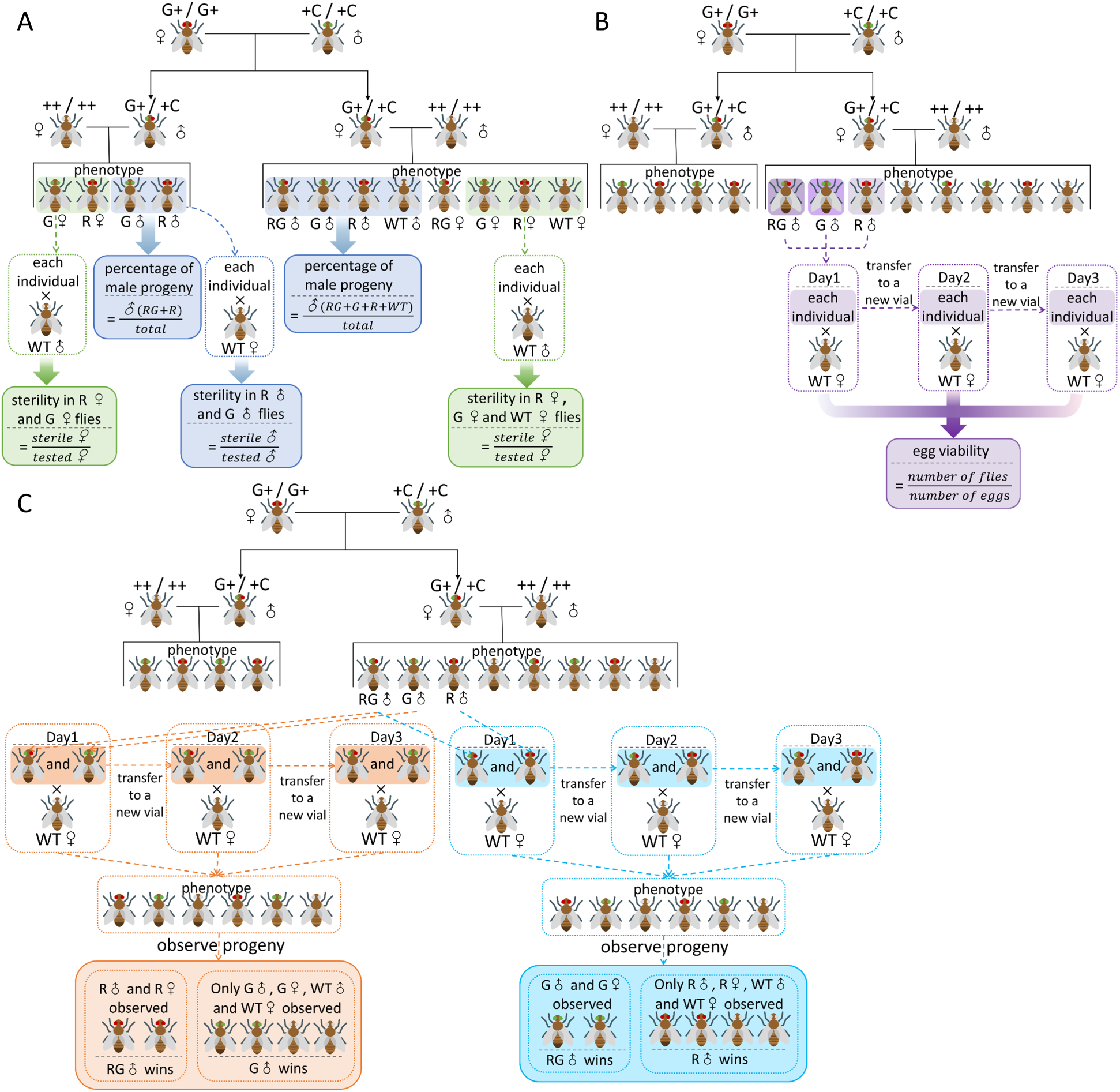
Crossing schemes and calculation of X-shredder performance parameters. **A.** Cross scheme used to assess sex-ratio distortion and female sterility. Flies homozygous for the gRNA construct were crossed with flies homozygous for the Cas9 construct to generate Cas9/gRNA-bearing males and females, which were subsequently crossed with wild-type flies. For crosses involving Cas9/gRNA-bearing males, progeny that was not simultaneously positive for DsRed and EGFP were individually crossed with wild-type (WT) to assess fertility. For crosses involving Cas9/gRNA-bearing females, male progeny that was not simultaneously positive for DsRed and EGFP were individually crossed with female wild-type (WT) to assess fertility. **B.** Cross scheme used to assess egg to adult viability. Cas9/gRNA-bearing males, Cas9-only males and gRNA-only males were assessed in separate crosses. Each individual male was paired with a wild-type female for three consecutive days and transferred to a fresh vial each day. **C.** Cross scheme used to assess male mating competitiveness. Cas9/gRNA-bearing males were competed against either Cas9-only males or gRNA-only males. One competitor male pair was placed together with a wild-type female, and both males were transferred to a fresh vial containing a new wild-type female each day for three consecutive days. Paternity was inferred from the fluorescent and sex phenotypes of progeny.

**Supplementary Figure 7.**
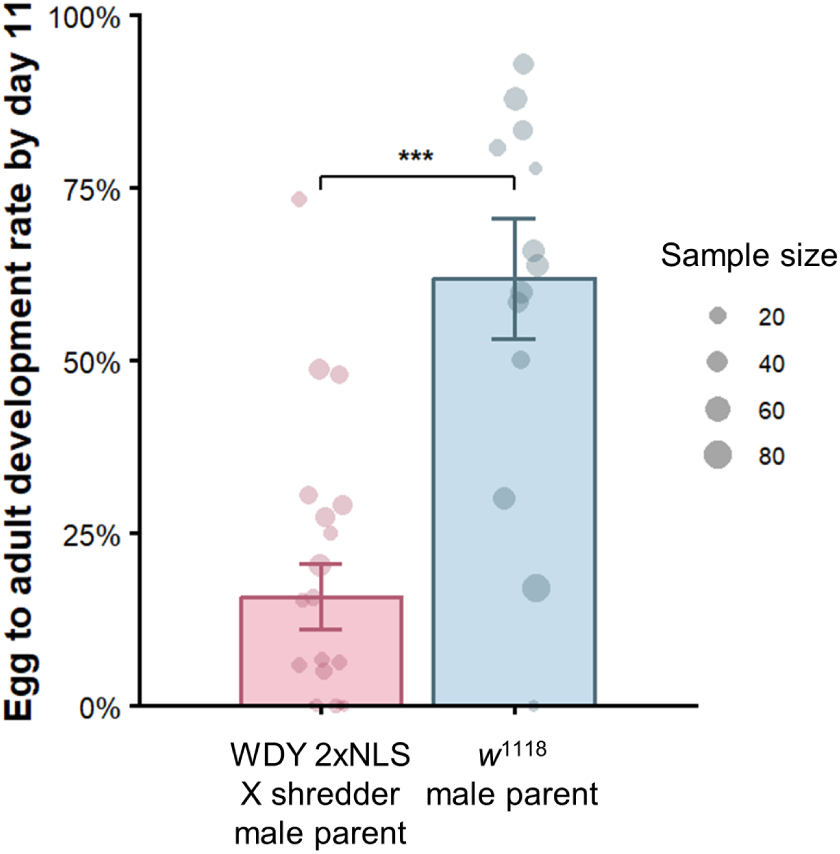
Day eleven egg to adult development frequency associated with X-shredder constructs. The graph shows the fraction of egg that develop into adults after eleven days. For panels C-E, each point represents an independent replicate, and point size represents the number of eggs scored. Error bars represent standard errors (SEs). Asterisks indicate significant differences relative to the Cas9/gRNA-bearing group (\*\*\**P* < 0.001). Source data are provided in Data Set S9.

**Supplementary Figure 8.**
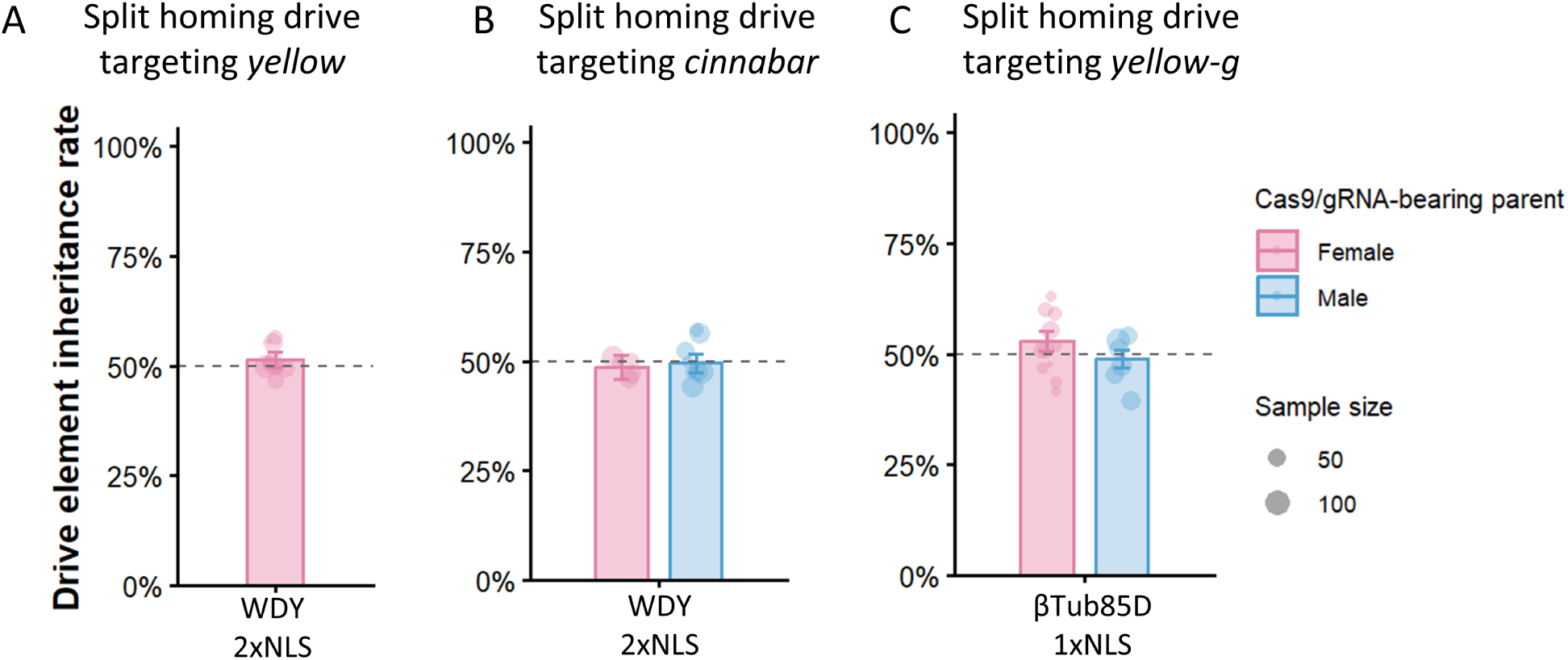
Drive inheritance rates in three split homing drive systems. **A.** Inheritance of the split homing drive targeting *yellow* supported by the indicated Cas9 element. **B.** Inheritance of the split homing drive targeting *cinnabar* supported by the indicated Cas9 element **C.** Split homing drive targeting *yellow-g* supported by the indicated Cas9 element. Individual dots represent replicate crosses, and dot size reflects the number of progeny scored in each cross. Source data are provided in Data Set S10.

**Supplementary Figure 9.**
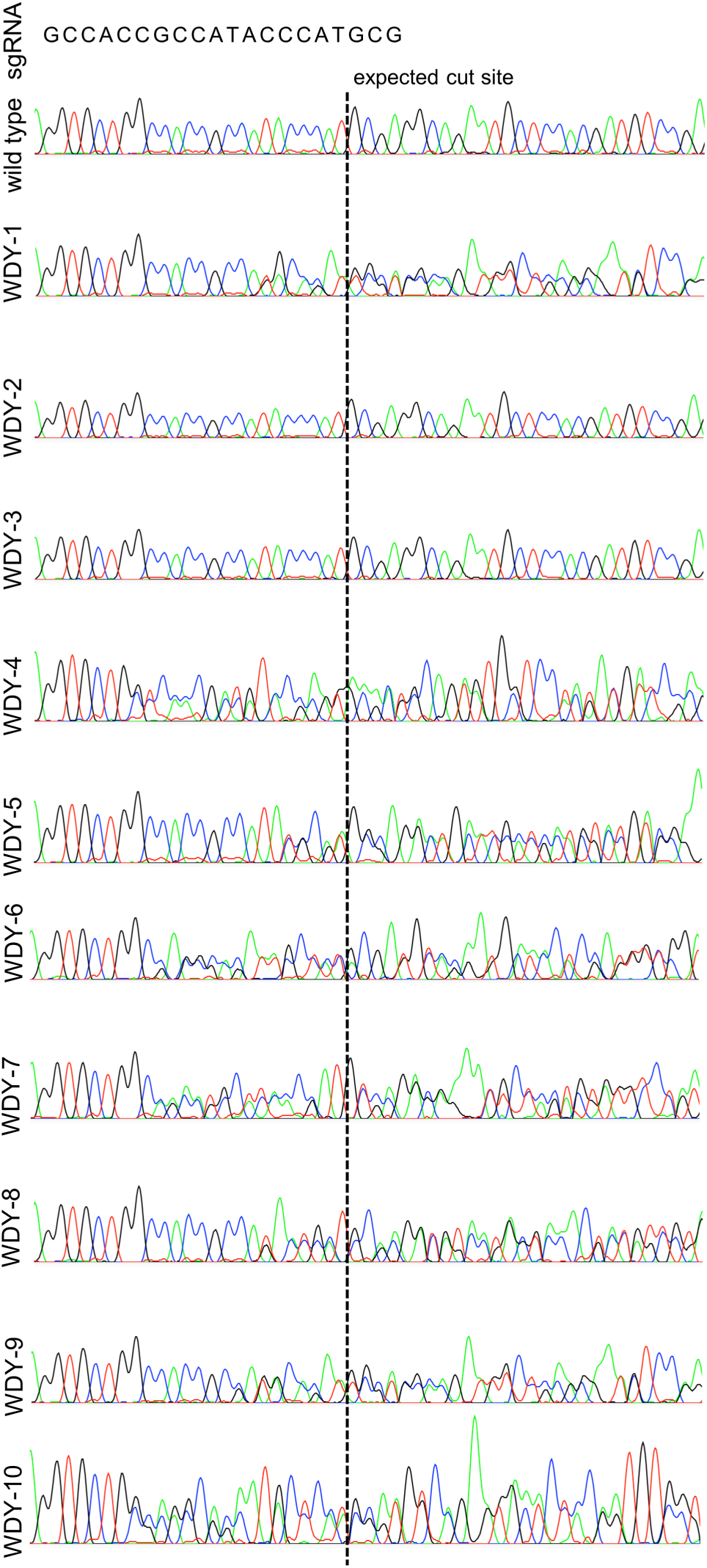
Target site sequencing at the cinnabar locus. Target site sequencing was performed on 10 non-drive progeny from male parents carrying both the *WDY* Cas9 element and the *cinnabar* drive element. The dashed line indicates the expected Cas9 cut site. Mosaic sequencing peaks at the target region were observed in 8 of the 10 progeny.

**Supplementary Figure 10.**
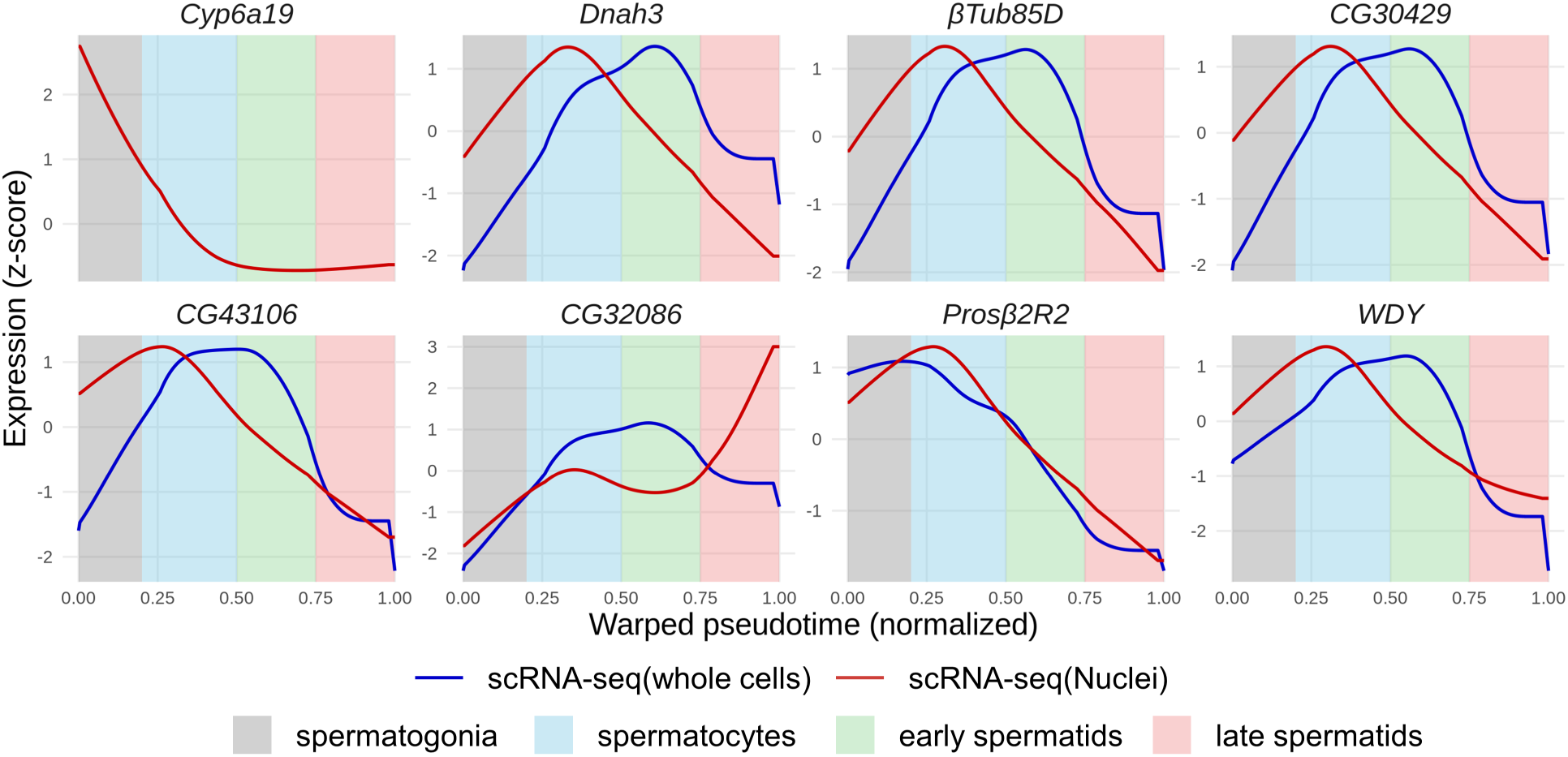
Expression profiles of selected genes in the adult *Drosophila* testis. Expression data were obtained from a previously published *Drosophila* testis scRNA-seq and snRNA-seq dataset^28^. *Cyp6a19* was not detected in the original whole-cell scRNA-seq dataset used for this analysis.

**Table S1.**
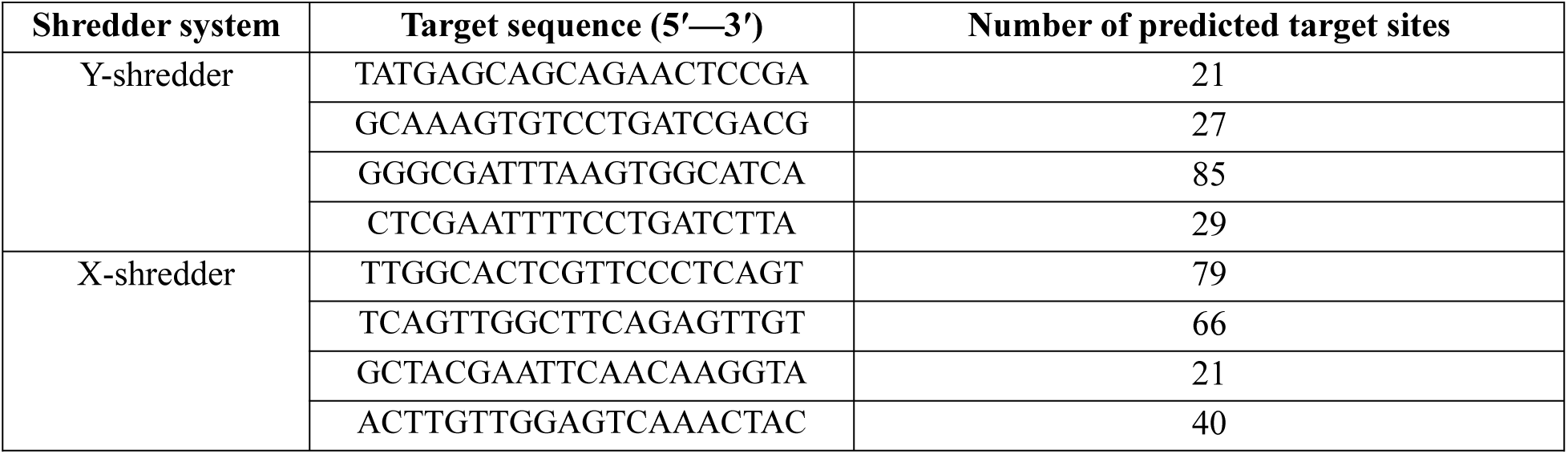
gRNAs used for X- and Y-shredder constructs.

**Table S2.** List of new Cas9 constructs.

| **Plasmid name** | **NLS number** | **Promoter/5′UTR** | **Length (bp)** | **3′UTR/terminator** | **Length (bp)** |
|---|---|---|---|---|---|
| SNc9βTubG | 1 | *βTub85D* | 1183/230 | *βTub85D* | 270/0 |
| SNc92dnanG | 2 | *Dnah3* | 541/191 | *nanos* | 839/78 |
| SNc92nG | 2 | *nanos* | 672/261 | *nanos* | 839/78 |
| SNc92sp5nG | 2 | *Prosβ2R2* | 128/92 | *nanos* | 839/78 |
| SNc92WDYnG | 2 | *WDY* | 477* | *nanos* | 839/78 |
| SNc92304nG | 2 | *CG30429* | 1062/62 | *nanos* | 839/78 |
| SNc92320nG | 2 | *CG32086* | 1036/31 | *nanos* | 839/78 |

Naming convention: SN = split nuclease, c9 = Cas9 with single NLS, c92 = Cas9 with dual NLS, G = EGFP
For length of Promoter/5′ UTR, the first number represent the number of nucleotides before the 5′ UTR, and the second represents the number of nucleotides in the 5′ UTR. For length of the 3′ UTR/terminator, the first number represents the length of the 3′ UTR, and the second represents the number of nucleotides included after the 3′ UTR.
\*Due to lack of detailed genomic annotation, represents the total 5′ UTR/promoter length.

